# Accelerating neuron reconstruction toward whole-brain light-microscopy connectomics

**DOI:** 10.64898/2026.12.03.771193

**Authors:** Dushan N. Wadduwage

**Affiliations:** School of Data Science, Department of Computer Science and Department of Physics, Old Dominion University, Norfolk, VA, USA

## Abstract

Expansion light microscopy resolves neural wiring on standard optical microscopes, but reconstructing neurons remains expensive. With the flood-filling networks (FFNs) currently demonstrated for light-microscopy-based connectomics (LICONN), it would take over 20,000 GPU-years to trace a whole mouse brain. To address this, we successively accelerated FFN tracing while measuring the accuracy at each modification on the public LICONN dataset. We tested lower-precision FFNs, smaller networks distilled from the original FFN, and a new encoder–decoder FFN architecture that reduces repeated processing. We also fine-tuned a state-of-the-art dense generalist segmentation model originally trained on electron-microscopy datasets. Our results suggest that careful engineering of mixed-precision layers can accelerate the original LICONN-FFN architecture with minimal accuracy penalties. We demonstrate one such “fast FFN” with 16-bit half-precision layers followed by a 32-bit full-precision output head that accelerated the original FFN nearly 5×. We also show that further architectural changes to speed up FFNs come with accuracy penalties, while fine-tuned dense segmentation remains suboptimal compared to most accelerated FFN variants. Scaled to a whole mouse brain, our fast FFN variant would bring the tracing of large objects from about 21,000 to about 4,400 GPU-years, setting the foundation to build faster neural tracers toward whole-brain light-microscopy connectomics in the future.

## Introduction

Synapse-resolution connectomes now exist for a whole adult fly brain (Dorkenwald et al., 2024; Scheffer et al., 2020) and for cubic-millimeter volumes of mammalian cortex, including the MICrONS volume of mouse visual cortex with more than 200,000 cells (The MICrONS Consortium et al., 2025), and the 1.4-petabyte H01 volume of human temporal cortex (Shapson-Coe et al., 2024). These maps rely on volume electron microscopy (EM) and on years of reconstruction work. Mapping neural circuits requires nanometer resolution over millimeter extents and produces data at rates that call for new algorithms (Lichtman and Denk, 2011; Lichtman et al., 2014); dense reconstruction rather than imaging has long been the limiting step (Motta et al., 2019). The fly brain alone took about 33 person-years of proofreading (Dorkenwald et al., 2024), and a recent assessment put a whole mouse brain at about 100,000 person-years with current practice (Wellcome, 2023). EM also carries little molecular information about the structures it resolves.

Expansion microscopy offers an optical route to the same resolution. Physically enlarging tissue embedded in a swellable hydrogel lets diffraction-limited microscopes resolve nanoscale structure (Chen et al., 2015; Tillberg et al., 2016), and iterative and single-step methods have pushed expansion to 10–20-fold (Chang et al., 2017; Truckenbrodt et al., 2018). Combined with fast light-sheet imaging, expansion has mapped circuits across whole fly brains and cortical columns with molecular contrast (Gao et al., 2019; Lillvis et al., 2022), and pan-protein or extracellular labeling recovers ultrastructural context that is otherwise the domain of EM (Michalska et al., 2024; M’Saad et al., 2025). Light-microscopy-based connectomics (LICONN) brings these advances together: about 16-fold expansion with dense protein labeling gives roughly 20 nm lateral and 50 nm axial effective resolution on a spinning-disk confocal microscope at about 17 MHz voxel rates, enough to trace axons and dendrites and to identify synapses with molecular annotation in mouse cortex (Tavakoli et al., 2025). Deep learning has become central to getting quantitative information out of such optical data, from image restoration (Weigert et al., 2018; Wang et al., 2019) to volumetric inference from sparse measurements (Huang et al., 2021) and self-supervised isotropic recovery (Ning et al., 2023).

Moving to light microscopy does not remove the reconstruction bottleneck. LICONN reconstructs neurons with flood-filling networks (FFNs) (Januszewski et al., 2018), the method that also underlies several EM connectomes (Scheffer et al., 2020; Shapson-Coe et al., 2024). An FFN traces one object at a time: starting from a seed, a deep convolutional network repeatedly predicts the object within a small field of view and moves to where the object continues. On LICONN data this produced no mergers (and 413 splits) in an 83,825 *μ*m^3^ test volume (Tavakoli et al., 2025). FFNs are among the most accurate automatic methods, but their accuracy comes “with substantially increased computational costs” (Januszewski et al., 2018), and large projects have chosen cheaper boundary or affinity networks for that reason (Dorkenwald et al., 2024). Affinity-based methods predict, for every voxel, whether it belongs to the same object as its neighbors, in one pass over the whole volume, and then partition the volume by watershed and agglomeration (Turaga et al., 2010; Lee et al., 2017; Funke et al., 2019; Zlateski and Seung, 2015; Wolf et al., 2021). On EM benchmarks such methods have reached FFN-level accuracy at about two orders of magnitude lower cost (Sheridan et al., 2023). More recently, vision transformers (Dosovitskiy et al., 2021; Hatamizadeh et al., 2022), generalist segmentation models trained across many microscopy datasets (Kirillov et al., 2023; Archit et al., 2025; Zhang et al., 2024) and learned error correction (Schmidt et al., 2024) have been proposed to cut reconstruction costs further (Januszewski and Jain, 2024).

For expansion data, two questions remain open. First, how much of an FFN’s cost is algorithmic and how much is overhead that can be removed without changing its output? Graphics-processor execution and reduced numerical precision (Micikevicius et al., 2018; NVIDIA Corporation, 2017) are standard ways to speed up neural networks, but an iterative tracer feeds each output back into its next input, so it is not obvious which of these speed-ups preserve the reconstruction. Part of the cost may also be structural: an FFN combines image and object mask in its first layer, so its whole network is re-evaluated at every step, although consecutive steps see largely the same image. Promptable segmenters avoid this by encoding the image once and decoding each query with a small network (Kirillov et al., 2023), but whether a tracer survives such a split is untested, as is whether a distilled (Hinton et al., 2015) network with fewer layers can keep the tracer’s accuracy. Second, can dense affinity models, including generalist models pretrained on EM, reach FFN accuracy on expansion images, which differ from EM in contrast, anisotropy and labeling? The accuracy-against-cost trade-off has so far been measured on EM (Sheridan et al., 2023), and adapting such models to new expansion data is itself a cost that depends on processors and training choices (Goyal et al., 2017; Shallue et al., 2019).

The public LICONN images, trained FFNs, and proofread segmentation let us measure these costs within one reconstruction task. We followed the FFN from its reference implementation through faster execution and changes to its arithmetic, then used its predictions to train smaller student FFNs. We then fine-tuned a generalist dense model called SegNeuron (Zhang et al., 2024) and compared our FFN variants to show how much time can be saved at the reference accuracy and how much further saving requires a loss of accuracy.

## Results

### Network evaluations account for three quarters of LICONN-FFN reconstruction cost, and the work surrounding the network for the remaining quarter

The cost of reconstructing a LICONN volume begins with the repeated work needed to follow a neuron. LICONN images expanded mouse cortex at an effective voxel size of 18 × 18 × 24 nm and reconstructs it with a flood-filling network (FFN) (Tavakoli et al., 2025; Januszewski et al., 2018) (Fig. 1a,b). We used the authors’ public images, proofread segmentation and trained network, following their inference notebook. After reproducing its example trace on a CPU, we moved inference to a V100 graphics processor. The GPU masks agreed closely with the CPU masks while taking 20 times less time; for all following experiments we treat this GPU implementation as the baseline.

**Figure 1.**
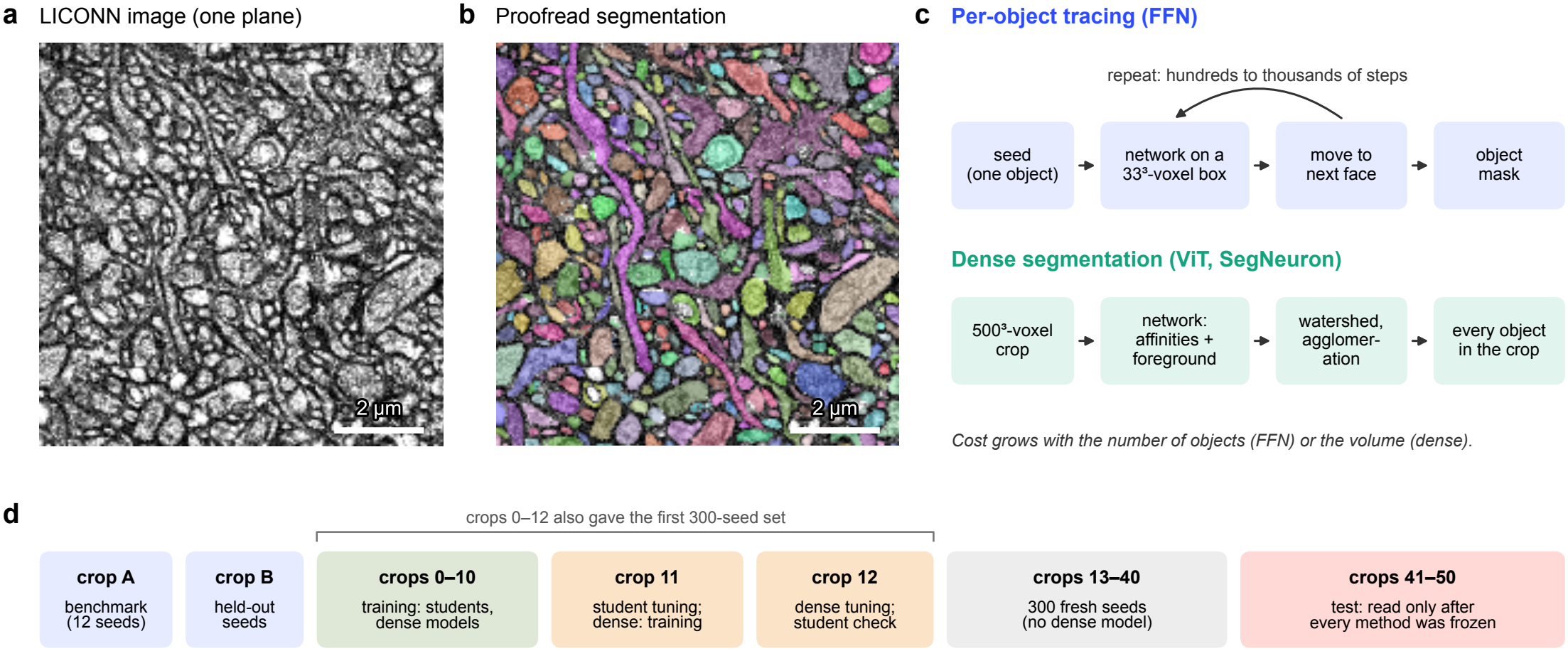
LICONN data, reconstruction approaches and study design. **a,** One image plane of a 500^3^-voxel crop of the public LICONN volume (crop A). Voxels are 18 × 18 × 24 nm at tissue scale. **b,** The authors’ proofread segmentation of the same plane. **c,** The two ways of segmenting the data. A flood-filling network traces one object at a time: at each step it evaluates the network on a 33^3^-voxel box, then moves the box to one of its faces. Dense methods instead predict affinities and foreground across the whole crop, then split it into segments by watershed and agglomeration. **d,** The role of each crop, fixed before the study: seed sets, training and tuning crops, and the ten test crops, which were read only after every method was frozen.

At a tracing step, FFN evaluates a network with 20 residual blocks on a 33^3^-voxel box, updates its estimate of the object and decides where to move next (Fig. 1c). The network evaluation accounts for about three quarters of the step’s time on the V100. The remaining time goes to bookkeeping around the network. A dendrite can require hundreds or thousands of these steps. Reconstruction time therefore grows both with the number of objects wanted and with the length of their traces. This gave us two places to look for savings: the work surrounding the network and the network evaluation itself.

In the rest of the text we call the authors’ 20-block network full FFN, to distinguish it from the FFN variants we introduced. Each result names the model and its setting: number format, fast tracer or not, and the number of objects traced at once.

### A bitwise-exact fast tracer can reduce the overhead surrounding the network and make better use of the GPU

The bookkeeping around the network could be made cheaper while retaining FFN’s tracing logic. In the reference implementation, choosing the next move requires copying the network’s output from the GPU to the CPU and finding the maximum on the faces of its box. We kept the image and the object’s mask estimate on the GPU (FFN’s canvas: the predicted mask over the whole crop, updated at every step), computed those face maxima there and returned only six scores and positions per step. The CPU continued to run FFN’s logic for choosing moves: a queue of candidate positions and a record of positions already visited. This fast tracer produced bit-for-bit identical traces: the same mask estimates, the same sequence of visited positions (the visit history) and the same number of steps. For full FFN in 32-bit full precision, it produced a 1.12× speed-up on the V100 (Supplementary Fig. 1a). As shown in the next sections, removing that overhead helped more for faster FFN variants.

With the work around the network reduced, the network itself took most of each step. We sped it up in two ways that left its output unchanged. First, we ported the authors’ network to PyTorch and ran it on a newer NVIDIA B200 GPU (NVIDIA Corporation, 2024), where it reproduced their example trace step for step (Methods). Second, we traced several objects at once in a batch, sending all their boxes through the network in one call. The fast tracer kept this efficient, because each object returns only a few scores to choose its next move. Batching did not change any trace, and tracing 32 objects at once made full FFN 1.5 times faster (Table 1). Of note, the gain through batching is modest and did not scale linearly with the batch size; batching shares each network call, but not each object’s own computation. It was larger when the arithmetic was cheaper, reaching 2.4-fold in mixed precision (Supplementary Fig. 1a; introduced below).

**Table 1.** Speed and accuracy of all models on the ten test crops. The test set consists of ten unseen crops (41–50) containing 4,579 objects, and all times were measured on one B200 GPU. The students ran at fast FFN’s setting. F1, recall and precision are means over objects. ΔF1 is the mean per-crop difference in F1 from fast FFN, with its 95% confidence interval. An object has a merge if its segment contains at least 1,000 voxels of another labeled object, and a trace is a runaway if it takes at least three times as many steps as full FFN in float32. Time is the total over the ten crops (Methods).

| **method** | **GPU** | **F1** | **recall** | **precision** | **ΔF1 vs fast FFN (95% CI)** | **objects with a merge** | **merged voxels** | **runaways** | **time, ten crops** | **s per object** |
|---|---|---|---|---|---|---|---|---|---|---|
| full FFN, float32, 1 at a time | B200 | 0.885 | 0.869 | 0.953 | – | 631 | 146.5 M | – | 12,984 s | 2.84 |
| full FFN, float32, 32 at once | B200 | 0.885 | 0.869 | 0.953 | – | 631 | 146.5 M | – | 8,739 s | 1.91 |
| fast FFN (full FFN, mixed precision, 32 at once) | B200 | 0.885 | 0.868 | 0.954 | reference | 627 | 156.9 M | 38 | 2,688 s | 0.59 |
| encoder–decoder student | B200 | 0.857 | 0.852 | 0.933 | −0.028 (−0.035, −0.021) | 911 | 309.3 M | 171 | 1,780 s | 0.39 |
| 8-block student | B200 | 0.859 | 0.839 | 0.947 | −0.026 (−0.032, −0.020) | 731 | 195.5 M | 131 | 1,551 s | 0.34 |
| 4-block student | B200 | 0.837 | 0.806 | 0.942 | −0.049 (−0.058, −0.040) | 873 | 122.3 M | 112 | 971 s | 0.21 |
| fine-tuned SegNeuron | B200 | 0.828 | 0.795 | 0.935 | −0.058 (−0.065, −0.051) | 816 | 107.7 M | – | 2,281 s | 0.50 |

### Carefully engineered mixed-precision layers can accelerate FFNs with minimal accuracy penalties

We first made the network evaluation cheaper by lowering its numerical precision, without changing the network (NVIDIA Corporation, 2017; Micikevicius et al., 2018). Half precision (float16) made the network several times faster and changed very few voxel decisions when it was given the same recorded inputs as full precision (Supplementary Note 6). In a full trace, however, each output decides the next input and move. The examined half-precision traces departed from their full-precision counterparts, usually by choosing a different voxel on the same face of the box, and on other seeds some of them merged with a neighboring neuron or stopped early (Supplementary Fig. 1b; Supplementary Notes 1 and 6). We also tried bfloat16, the other common 16-bit format; it changed more decisions than float16 and caused a large merge on one benchmark seed, so we did not pursue it (Methods).

Keeping the network’s output head in full precision (float32) removed most of this disagreement while keeping the speed of half precision in the rest of the network. We call this number format mixed precision. Its traces agreed with full precision far more often, but on fresh seeds it still added a few merges, all in dendrites, and a few early stops (Supplementary Fig. 1b). On the B200, mixed precision needed one further fix: some outputs were not finite numbers, and dividing the network’s residual stream by 16 removed them. In exact arithmetic the scaling changes only the relative size of LayerNorm’s small constant, but in float16 it also changes rounding, so the traces differ from unscaled ones (Methods). We call full FFN in mixed precision, with this scaling and 32 objects traced at once, fast FFN. The development runs that led to it are summarized in Supplementary Fig. 1 and Supplementary Note 6.

On the ten test crops, fast FFN was 4.8 times faster than full FFN in float32 traced one object at a time, and both reached the same mean F1 (Table 1; Fig. 2b). Most of this gain came from the number format and the rest from batching (see Table 1, first three rows; Fig. 2b; and Supplementary Note 6). However, the same mean F1 hides changes to individual traces (Fig. 2c,d). Fast FFN made some traces worse, adding a merge or stopping early, and made about as many better. Most objects were reconstructed almost identically, but about one in 25 differed substantially. The speed therefore came without a loss in average accuracy, but not with identical reconstructions.

**Figure 2.**
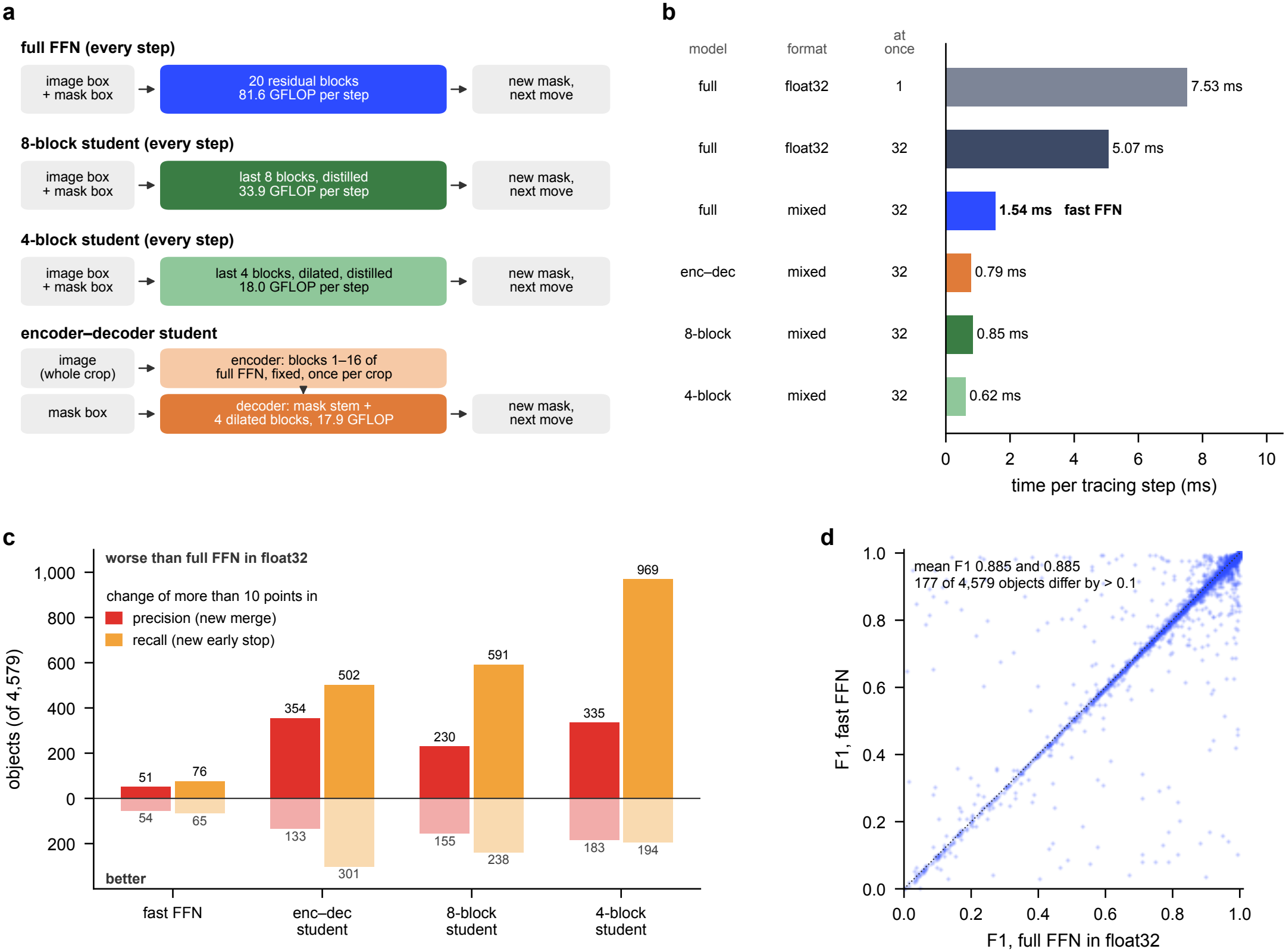
Faster FFNs on the ten test crops. **a,** The four networks. Full FFN runs all 20 residual blocks on the image and mask at every step. The 8-block and 4-block students keep full FFN’s input and output layers but only its last eight or last four residual blocks (dilated in the 4-block student). The encoder–decoder student encodes the image once per crop with full FFN’s first 16 blocks, kept fixed, and then runs only a mask stem and four dilated blocks at each step. All three students were trained by distillation from full FFN. **b,** Time per tracing step on one B200, over the 4,579 test objects. For each run, this is the total crop time divided by the steps of all its traces, and it includes the encoder–decoder student’s encoder. All runs use the fast tracer, and the mixed-precision runs scale the residual stream by 1/16. The methods take different numbers of steps, so total times are given in Table 1. **c,** Objects that became worse (above the axis) or better (below) by more than 10 points compared with full FFN in float32 on the same object, in precision (red; worse means a new merge) or recall (orange; worse means a new early stop). An object can count in both. Full FFN in float32 with 32 objects at once matched one at a time on every object. **d,** Per-object F1 of fast FFN against full FFN in float32. For each object, recall is the share of the labeled neuron that the reconstruction contains, precision is the share of the reconstruction’s labeled voxels that belong to that neuron, and F1 combines the two (their harmonic mean); 1 is a perfect match.

### Distilled student FFNs trace faster than fast FFN but lose accuracy, mostly by stopping early

Reduced precision kept the network architecture unchanged. We also tried architectural changes that reduce the compute cost: skipping or postponing steps that appeared to add few voxel decisions, and removing residual blocks from the trained network. The former saved steps, but on some objects the trace missed part of the neuron (Supplementary Note 1 and Supplementary Fig. 2). The latter, removing blocks, was more damaging: blocks whose removal changed few decisions on recorded inputs could still make a trace stop early and miss much of the neuron. As with reduced precision, a small change to an isolated network evaluation did not imply a small change to the completed trace. A smaller network therefore had to be trained to trace well, not simply cut down.

We first trained two smaller FFN variants by keeping 8 or 4 of full FFN’s residual blocks (Fig. 2a). The 8-block variant retained full FFN’s input and output layers with its last eight residual blocks, and the 4-block variant the last four. In the 4-block variant, we dilated the blocks so that the mask could influence the faces of the box, where the next move is chosen. Second, a newly trained network could also avoid a larger source of repeated work: FFN processes the image again whenever the mask changes. Its image and object mask enter together in the first layer, so the whole network runs at the next step even though consecutive boxes largely overlap. We therefore built an encoder–decoder student that encodes the image once per crop and uses a small decoder to update the mask at each step (Fig. 2a). The encoder keeps the input layer and first 16 residual blocks of full FFN fixed. The decoder combines these image features with a mask stem and four residual blocks, so each step costs about a fifth of a full FFN step. We dilated the decoder’s blocks as in the 4-block variant, for the same reason.

We trained all three FFN variants as students by knowledge distillation (Hinton et al., 2015), asking them to reproduce full FFN’s predictions on the boxes and masks it met during its own traces, so no new labels were needed. The tracing procedure and thresholds stayed the same, and each student was trained on one B200 (Methods). Students trained only on full FFN’s own traces stopped too early when they traced on their own (Supplementary Fig. 1d). A student’s errors may take it to states that full FFN never visits, although we did not measure this directly. We therefore let the students trace the training crops, asked full FFN to label the boxes and masks they reached, and continued training on both sets in one further round (on-policy training (Ross et al., 2011)). This round substantially improved tracing on the student tuning crop, while the students’ loss on full FFN’s own states barely changed. They produced fewer early stops than the previous training round, but with more merges and occasional runaway traces, which take at least three times the steps of full FFN in float32 on the same object (Supplementary Note 6 and Supplementary Fig. 1d). Runaway traces can concentrate many errors in a few objects (Supplementary Note 4 and Supplementary Fig. 3).

On the ten test crops, every student took less time per step than fast FFN (Fig. 2b) and traced the crops 1.5 to 2.8 times faster, but was less accurate on every crop (Table 1). The encoder–decoder and 8-block students could not be distinguished by mean F1 despite their different designs, and the 4-block student lost the most. Compared with full FFN in float32, the students made many more traces worse than better, mostly by stopping early (Fig. 2c), and they ran away more often than fast FFN (Table 1).

### Fine-tuned dense segmentation is less accurate than fast FFN, mainly by splitting or missing parts of neurons

The student FFNs still traced each object separately, even in batches, whereas a dense model could share its computation across the whole volume. Dense models predict foreground and affinities between neighboring voxels throughout a crop, then partition the volume by watershed followed by agglomeration (Turaga et al., 2010; Lee et al., 2017; Funke et al., 2019) (Fig. 1c). We scored them in the same way as FFN, comparing the segment containing a seed with its proofread object. This let us ask whether replacing tracing altogether would give a better balance of speed and accuracy. Our first dense model, a three-dimensional vision transformer trained from scratch (Dosovitskiy et al., 2021; Hatamizadeh et al., 2022), failed numerically during training. Its last saved version before training failed placed only about half of each neuron in the seed’s segment on the dense-model tuning crop (Supplementary Fig. 4a,b; Supplementary Note 2). Given correct, label-derived outputs, the same post-processing segmented that crop accurately, so it could produce good segments from good predictions. This failed pilot led us to start from a pretrained model instead.

SegNeuron, a generalist model trained on electron-microscopy datasets (Zhang et al., 2024), separated neurons from background well, but its affinities barely distinguished two touching neurons from one. Fine-tuning on the LICONN training crops improved that distinction and raised its accuracy substantially, with our post-processing and with its own (Supplementary Fig. 4; Supplementary Note 7). On the dense-model tuning crop, full FFN remained more accurate. The two were close on most objects, and the larger differences came from a minority on which SegNeuron split or merged badly (Supplementary Fig. 4d).

On the ten test crops, fine-tuned SegNeuron was less accurate than fast FFN on every crop (Table 1). Its deficit lay mostly in recall. Its segments contained fewer merged voxels in total, but more objects had a merge. The accuracy gap therefore involved missed or split neurites as well as joined touching neurons.

Adapting SegNeuron also had a training cost. Fine-tuning took most of a day on a V100, and the same code ran several times faster per step on a B200 (Supplementary Fig. 5a). Short runs on four GPU generations reached closely agreeing validation losses. Larger batches made each training patch cheaper, but gave higher validation loss for the same amount of training data with the learning-rate scaling used here; those runs were not scored for segmentation accuracy (Supplementary Fig. 5b,c; Supplementary Note 3). Newer hardware thus shortened the adaptation loop, while filling it with larger batches did not preserve the same training result.

### Whether dense segmentation is cheaper than tracing depends on how many neurons are wanted per volume

The value of replacing tracing depends on whether the saving in time compensates for that accuracy gap. Fig. 3 shows three neurons drawn at random from about 4,600 test objects as reconstructed by every method, and Table 1 and Fig. 4 compare the methods over all of them. On the first neuron every method found almost all of it (Fig. 3a). On the second, full FFN, fast FFN, the encoder–decoder student and SegNeuron found about three quarters, while the 8- and 4-block students stopped after about a third (Fig. 3b). On the third, a thin neurite, only full FFN in float32 and fast FFN followed most of its length (Fig. 3c). None of these three reconstructions merged with another labeled neuron. A fourth neuron, drawn at random from the test objects on which at least one method made a merge, shows what a merge looks like: SegNeuron joined it to two neighboring neurons, the 8- and 4-block students each took in a small piece of one, and the other tracers followed it cleanly (Fig. 3d). Over all test objects, full FFN in float32 and fast FFN reconstructed the most objects almost perfectly and the fewest badly (Fig. 4b), while the students were fastest (Fig. 4a).

**Figure 3.**
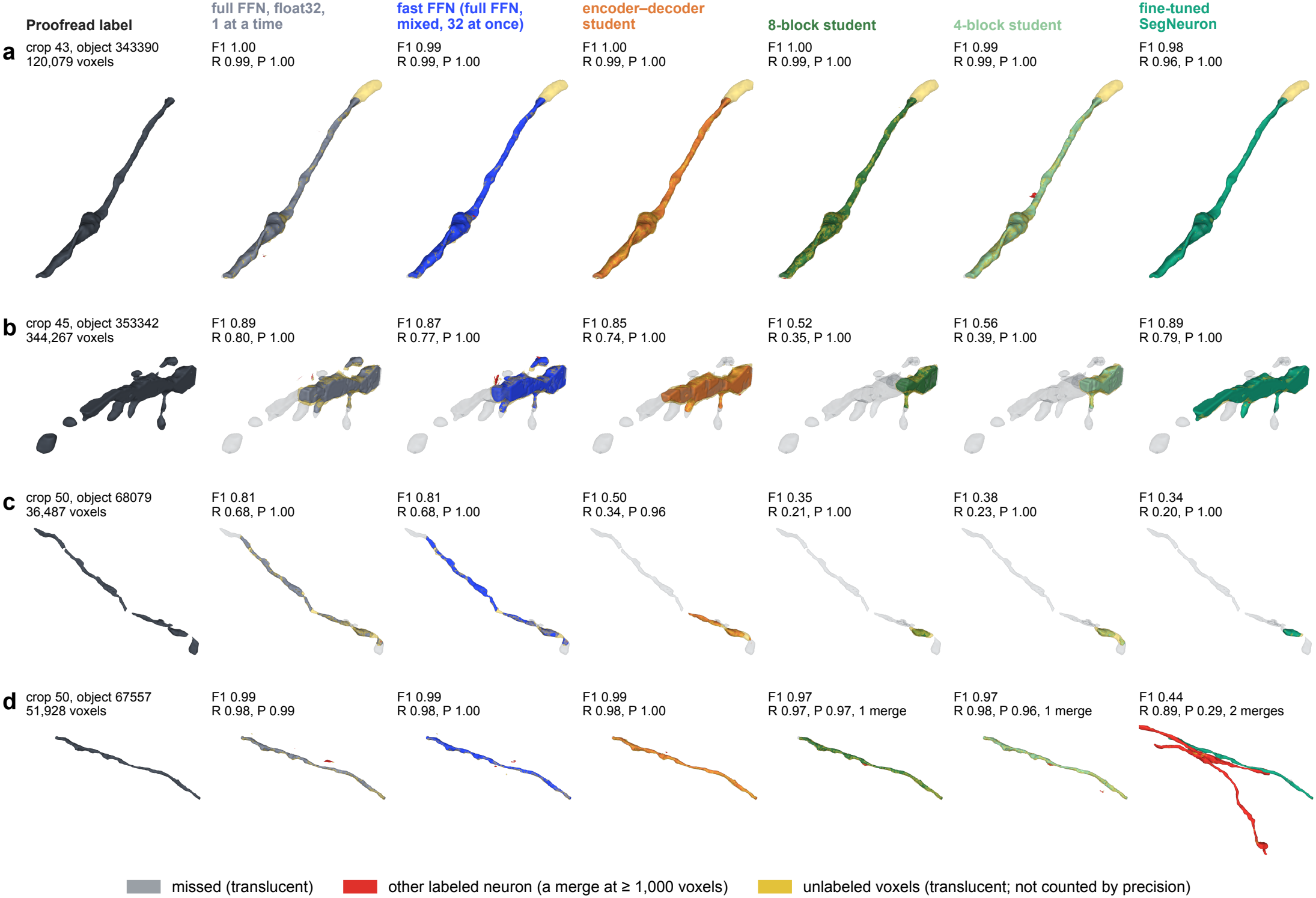
Four test neurons, reconstructed by each method. The neurons in a–c were drawn at random from the 4,579 test objects, with a fixed seed, before any reconstruction was viewed. The neuron in d was drawn at random from the 1,742 test objects on which at least one method made a merge, to show what a merge looks like. Columns, as in Fig. 4: full FFN in float32 one at a time, fast FFN, the encoder–decoder, 8-block and 4-block students, and fine-tuned SegNeuron. Solid color shows the part of the neuron the method found, and translucent gray the part it missed. Red shows voxels of other labeled neurons in the segment (a merge needs at least 1,000 such voxels). Translucent yellow shows unlabeled voxels in the segment, which precision does not count. Each panel’s caption gives the recorded F1, recall (R) and precision (P) for that object. **a,** All methods find almost the whole neuron. **b,** The 8- and 4-block students stop after about a third of it. **c,** Only full FFN in float32 and fast FFN follow most of a thin neurite. **d,** SegNeuron joins the neuron to two neighboring neurons, and the 8- and 4-block students each take in a small piece of one. Renderings are in perspective, in voxel units. Panels in a row share one camera view; rows are not to a common scale.

**Figure 4.**
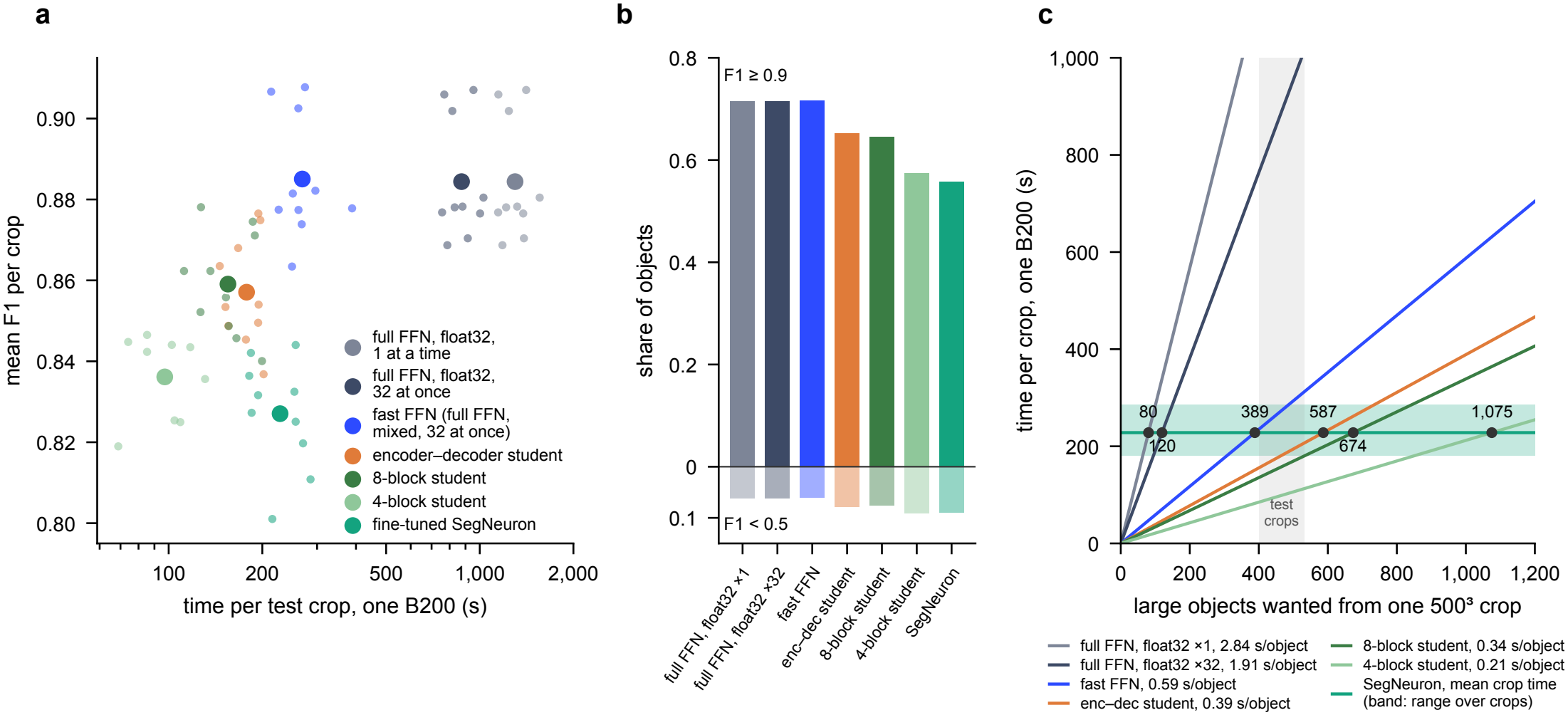
Accuracy and cost of all models on the ten test crops. **a,** Mean F1 against time, per test crop (small symbols) and over all ten crops (large symbols). Each method is shown on one B200 at its fastest setting, together with full FFN in float32 one at a time and 32 at once. **b,** Share of objects with F1 of at least 0.9 (upward) and below 0.5 (downward), over all 4,579 objects. **c,** Time against the number of large objects wanted per crop. Each tracer’s line extends its measured time per object over the ten crops. SegNeuron’s line is its mean crop time, and the band its range across crops. Dots mark the break-even points from the ten crops’ totals. The shaded region is the range of large objects in the test crops (401–532).

SegNeuron’s position depends on how many objects are wanted, because its crop time does not depend on the number of objects, while a tracer’s cost grows with each trace (Fig. 4c). SegNeuron was cheaper than full FFN in float32 on every test crop. Against fast FFN, it became cheaper above about 390 objects per crop, close to the 401–532 large objects the test crops held, and it was cheaper on seven of the ten. The students moved the break-even higher still, and the 4-block student was cheaper than SegNeuron on every crop. Hardware and batching changed the crossover substantially (Supplementary Note 8 and Supplementary Table 2).

SegNeuron’s time includes process start-up and model loading, and more than half of it is CPU post-processing, whose speed varied between the two nodes used; these and other timing differences are described in Methods (Timing and cost comparison; Measurement scope).

## Discussion

Expansion microscopy methods such as LICONN can now image tissue at synaptic resolution, but reconstructing neurons from those images remains a bottleneck, and LICONN reconstructs them with FFNs that trace one object at a time. We asked how much of that tracing cost could be removed without changing the reconstruction, and whether a dense model could replace tracing on expansion images. Removing overhead, tracing objects in batches and lowering the numerical precision of most of the network (mixed precision) made FFN about five times faster at the same mean accuracy against the proofread segmentation. Smaller networks and dense segmentation saved more time, but only by losing accuracy. However, fast FFN, while matching full-precision FFN on average, produced different traces for some objects. Equal mean accuracy can therefore coexist with new merges and early stops, and the choice of an accelerated implementation depends on the errors a reconstruction workflow can accept.

The arithmetic experiments show why this choice needs to be made from completed traces. Full FFN evaluated entirely in float16 agreed closely with float32 on recorded inputs yet produced different movements and errors when its outputs were fed back into the tracer. Small perturbations at critical boundaries are one possible explanation, but we did not establish the mechanism. The distilled students gave a related result: their loss on full FFN’s states barely moved while their closed-loop accuracy improved. For an iterative reconstruction method, an isolated prediction measures a different part of the task from following a neuron through hundreds of steps. Thus closed-loop tests on many fresh objects are needed to judge an acceleration that changes computation.

The student FFNs offer further savings without requiring new manual labels. Their test-crop deficits were about 0.03 mean F1 for the 8-block and encoder–decoder students, and 0.049 for the 4-block student. Training the students further on the boxes they met while tracing on their own reduced early stopping, but brought more merges and runaway traces. Detecting and stopping those runaways is a direct target for improvement. Fine-tuning against proofread labels could also let a student move beyond reproducing its teacher and potentially exceed it. We tried only one way of removing blocks, retaining the last residual blocks, and the encoder–decoder and block designs differ in several respects. More variants could be examined systematically to find the right balance between accuracy and speed in a full connectomics pipeline.

Dense segmentation has a different advantage for LICONN’s eventual aim of reconstructing the volume densely. Segmenting a whole crop includes small objects as well as the large ones scored here, while FFN must trace them separately. The tuning crop contained 1,541 labeled objects, of which we traced 457. We have not measured the cost of tracing the remaining small objects, so the reported break-evens count large objects. On EM benchmarks, affinity models with auxiliary shape targets have matched FFN accuracy at about two orders of magnitude lower cost (Sheridan et al., 2023). Fine-tuned SegNeuron did not reach that accuracy on LICONN, and its advantage in time over fast FFN depended on object count. More than half its measured time was spent in single-process CPU post-processing. Moving watershed and agglomeration to the GPU could plausibly bring crop time closer to network time, but that saving remains unmeasured.

Closing SegNeuron’s accuracy gap will require better separation and recovery of neurites. On the tuning crop, three quarters of different-neuron pairs still received affinity of at least 0.5 after fine-tuning, consistent with the merges seen there. On the test crops, lost and split neurites were also important. Additional molecular channels available through LICONN could supply better boundary information. Losses weighted toward touching neurons could also help separate them, alongside more labeled training volume. Simply extending the same training is less promising: validation loss changed by 3% over its last 44,000 steps. The shorter fine-tuning time on newer GPUs makes these changes less costly to investigate.

The evidence comes from one volume at one depth. The test crops occupy the last positions of a fixed order, some share faces, and some object IDs recur across crops, so they are not fully independent. Full FFN, the authors’ network, may also have been trained on proofread data from those crops. Tuning results may be optimistic because those crops helped select settings, including stream scaling, and which saved version of each trained network to use. Each network was trained once. Scoring also stops short of a finished connectome. We evaluated FFN traces individually, without the authors’ consensus, agglomeration and proofreading stages. Our per-object score is therefore not one of the whole-segmentation metrics usually reported, such as variation of information or run length (Methods). Those traces can overlap, whereas SegNeuron produces a partition. Precision ignores unlabeled voxels for both methods, so a segment can absorb an unproofread neurite without a counted error. These limits matter when relating the measured F1 to the work still needed for reconstruction.

Despite these limitations, our measurements give a first estimate of what tracing would cost at the scale of a whole brain. Each test crop covers 972 *μ*m^3^ of tissue, so a cubic millimeter of LICONN cortex holds about a million such crops, and a mouse brain, about 500 mm^3^ (Wellcome, 2023), about 500 million. At the crop times measured on one B200, the large objects of a cubic millimeter would take about 42 GPU-years with full FFN in float32 one object at a time, and about 9 with fast FFN; SegNeuron would segment it in about 7 and the 4-block student trace it in about 3 (Methods). For a whole mouse brain, fast FFN’s figure becomes about 4,400 GPU-years against 21,000 for full FFN in float32, or about four years on a thousand B200s. These figures assume that this volume’s density of large objects holds across the brain, and they leave out small objects, stitching between crops, data movement and proofreading, so they are a lower bound for a full tracing pipeline. They show that the execution and precision changes measured here move whole-brain light-microscopy reconstruction from tens of thousands of GPU-years toward thousands, and that further factors of similar size, from smaller models or faster post-processing, would be needed to make it routine. The most direct route is to recover the smaller models’ lost accuracy while cutting the cost of their remaining tracing or post-processing steps.

A LICONN microscope images one of our crops in under half a minute; even fast FFN needs minutes of GPU time to trace it (Methods). For light-microscopy connectomics, the bottleneck is no longer seeing the neurons but following them. Our results show that this bottleneck can be pushed back without giving up accuracy, one measured factor at a time.

## Materials and methods

### Data

We used the public LICONN release (Tavakoli et al., 2025) (CC BY 4.0): the image volume ExPID82_1 at 18 × 18 × 24 nm (scale 1, 3,825 × 4,870 × 795 voxels), the proofread segmentation 231030_agg_240123 and the FFN checkpoint (the authors’ saved trained weights) axde_59110972, read from the gs://liconn-public bucket.

### Study design and evaluation

Development used separate crops, and the final comparison used ten test crops not used in development. Fig. 1d shows the role of each crop. We placed 500^3^-voxel crops on a fixed grid (x0 = 100 + 500i, y0 = 83 + 500j, z0 = 111), in an order fixed in advance, and kept crops with at least 50% labeled voxels. Crop A, the notebook’s crop, supplied the benchmark of 12 seeds: 6 axons, 5 dendrites and the notebook seed. Crop B supplied held-out seeds. Crops 0–12 supplied the first 300-seed set, and crops 13–40 supplied 300 fresh seeds from 28 further crops. Dense models trained on crops 0–11 and used crop 12 for tuning (the dense-model tuning crop). They did not segment crops 13–40, which remain in reserve for dense segmentation. The encoder–decoder student trained on crops 0–10, used crop 11 for validation (the student tuning crop, also used for B200 timing) and was checked once on crop 12. The 8- and 4-block students were developed after that check, trained on crops 0–10 and scored on crop 11 before the test, without being scored on crop 12. None of the students read crops 13–40.

Crops 41–50, the last ten positions of the fixed order, were the test set. Their role and the analysis were fixed before the crops were downloaded, and every test job checked the crop files against checksums recorded at download (SHA-256 fingerprints, which change if any bit of a file changes). These crops contained 401–532 large labeled objects apiece, 4,579 in total. Large objects are those that pass the benchmark’s size rule below, of any class. We seeded them at their deepest point, as on crops 11 and 12, and traced them all. A neuron can cross crop boundaries. Three pairs of test crops share a face, and 418 object IDs were scored in more than one crop. We kept these objects in the analysis. The test crops are not a fresh random sample, and full FFN was trained by the volume’s authors on proofread data from the same volume, possibly including these crops.

Benchmark seeds were proofread axons and dendrites with at most 350,000 voxels in the crop and at least 20,000 inside the 16-voxel margin. The seed was the voxel farthest from the object boundary by anisotropic distance. Each 300-seed set took up to 15 dendrites and then axons to fill 30 seeds per crop. A trace’s mask is the connected region, containing the seed, of voxels with a predicted probability of at least 0.6. Recall is the fraction of the proofread object’s voxels inside the mask. Precision is the fraction of the mask’s labeled voxels that belong to the object, so unlabeled voxels (label 0) are ignored. F1 is their harmonic mean, 2PR/(P + R). A merge is another labeled object contributing at least 1,000 voxels. A new merge is a precision drop of more than 10 points relative to full FFN in float32, and a new early stop is a recall drop of more than 10 points. New merges and new early stops are therefore changes relative to full FFN, not counts of the merges in a segment. Runaways take at least three times the steps of full FFN in float32 on the same object. This per-object score differs from the metrics usually reported for whole segmentations. Variation of information, with its split and merge parts (Meilă, 2007; Nunez-Iglesias et al., 2013), and the adapted Rand error (Rand, 1971; Arganda-Carreras et al., 2015) compare two partitions of the volume. Expected run length measures how far skeletons can be followed before an error (Helmstaedter et al., 2011; Januszewski et al., 2018). These metrics need a single segmentation without overlaps, or skeletons of the neurons. FFN traces were scored individually and can overlap; a partition would need the authors’ consensus and agglomeration steps, which we did not run. We therefore scored every method by the segment containing each seed, comparing tracers and dense models object by object in the same way. As a result, a neuron split into several pieces counts only through the recall lost by the seed’s piece, not by the number of pieces, and errors confined to objects that were not scored, such as small ones, are not counted. Our values are therefore not directly comparable with published variation of information, Rand error or run lengths.

The initial benchmark on the 12 benchmark seeds used a 1% tolerance on mean and per-seed accuracy and on merges (the 1% rule, given in full in Supplementary Note 1). The step policies and residual-block drops failed it, and bfloat16 created a large new merge on a benchmark seed. Float16 passed on the 12 benchmark seeds but failed on held-out seeds. The larger 300-seed rule allowed at most 3 new merges and 3 new early stops (1%), with mean recall and precision falling by at most 1 percentage point. Float16 failed with 10 new early stops. Full FFN in mixed precision passed on the first 300 seeds with 1 new merge and 1 new early stop, but these seeds had participated in choosing it. On the 300 fresh seeds it failed the pre-specified rule with 5 new merges. Its 3 early stops and mean recall and precision changes of −0.16 and −0.48 points passed. The new merges were all in dendrites: 5 of 114 (4.4%; one-sided 95% upper bound 9.0%). Axons had none (0 of 186). The upper bound assumes independent seeds and is therefore optimistic.

After this failure, we relaxed the tolerance from 1% to 2%, allowing 6 of 300 seeds to gain a merge and 6 to stop early. Under the revised rule, full FFN in mixed precision passed both seed sets with axons and dendrites pooled. Its dendrite new-merge rate of 4.4%, about one in 23, was more than twice the revised limit. The fresh-seed result is therefore a pass under a tolerance revised after seeing the data, not a confirmation of the original plan. In total, 1.7% of traces gained a merge, and merged voxels rose from 2.93 M to 5.47 M. The revised rule was set before the test crops were read. Stream scaling (see Variants, number formats and stream scaling) was also added after the plan was written, when non-finite outputs appeared on crop 11, and was chosen on that crop. The fresh-seed comparison evaluated mixed precision on the V100, and the test crops evaluated fast FFN on the B200; the two differ in framework, GPU and scaling.

Before training the encoder–decoder student, we set a pass criterion on crop 12: mean F1 of at least 0.86 and crop time at most half that of full FFN on the same GPU. With both networks in float32 and one object at a time on a B200, the encoder–decoder student reached 0.866 against 0.888 for full FFN and took 479 s against 1,074 s. It passed narrowly: the F1 deficit of its 16 runaway traces alone was larger than the margin by which it met the F1 criterion (Supplementary Note 4 and Supplementary Fig. 3). Crop 11 selected the encoder–decoder student’s decoder, training round and checkpoints, and the block students’ checkpoints. Crop 12 selected SegNeuron’s threshold and checkpoint. Results on these tuning crops, including the stream-scaling choice, are therefore likely optimistic.

Settings and checkpoints were fixed before the test crops were read: full FFN in float32 one object at a time, fast FFN, and the encoder–decoder, 8-block and 4-block students at fast FFN’s setting with their crop-11 checkpoints, in the PyTorch port on one B200 per run with TF32 (the GPU’s reduced-precision mode for float32 arithmetic) off. Before each run, every network file was checked against its checksum. Full FFN in mixed precision used the fast tracer on one V100 per crop, and fine-tuned SegNeuron used threshold 0.6 on one V100 per crop (Supplementary Table 2). Each method ran as a separate job on each crop. The later B200 SegNeuron timing is described under Timing and cost comparison.

Fast FFN was compared with float32 on the same GPU under the revised rule, pooled over the 4,579 test objects: at most 2% new merges and 2% new early stops, with mean recall and precision changes of at least −1 point. It passed with 51 new merges and 76 new early stops, each below the limit of 91.58, and mean changes of −0.07 recall and +0.10 precision points. In the other direction, it avoided 54 of float32’s merges and extended 65 of its traces. This pooled count has no correction for the dependence between crops or repeated object IDs. Among 73 classified dendrites there was one new merge, too few to confirm or exclude the earlier dendrite rate. Among 216 classified axons, seven traces stopped early (3.2%).

For comparisons between methods, the unit was the crop. We calculated paired differences in mean F1 across ten crops and their 95% t-intervals with 9 degrees of freedom, without adjustment for multiple comparisons. A percentile bootstrap over crops (10,000 resamples) gave the same claim for each comparison. The pre-specified non-inferiority margin for the student FFNs was 0.02 F1. A student was called worse than FFN when its interval lay below zero and its lower end was at or below −0.02. All three students were worse by this criterion: their mean deficits were 0.0280 (95% interval 0.0212–0.0348), 0.0260 (0.0198–0.0321) and 0.0489 (0.0399–0.0579), respectively. They were less accurate on all ten crops, and none was shown to be within 0.02 of FFN. Not all were shown to be worse by more than 0.02, however: the encoder–decoder and 8-block students’ intervals end close to the margin, and some crop differences were smaller than 0.02. The 8-block minus the encoder–decoder student was +0.0020 (−0.0017 to +0.0057), so the two could not be distinguished. Full FFN exceeded SegNeuron on all ten crops by 0.058 (0.051–0.065), both as fast FFN on the B200 and in mixed precision on the V100.

A run that did not finish, or that produced non-finite outputs, would have counted as a failure of its method; none did. Non-finite outputs were counted in the four float16 B200 runs and in SegNeuron, and none were found; the float32 and V100 runs of full FFN did not count them. The analysis script was written and tested before the runs, and an automated test repeats the analysis from the result files. We do not report skeleton-based expected run length, because it failed a pre-specified validity check on the fresh seeds.

### FFN inference and reference

FFN inference follows the authors’ notebook at google/ffn commit 12d680e (JAX), with the connectomics library at the last commit before it, the authors’ checkpoint, a 33^3^-voxel field of view, 20 residual modules and the notebook’s thresholds. GPU runs used JAX 0.4.38 with CUDA 12.6 and cuDNN 9.6 on Tesla V100-SXM2-16GB GPUs, with JAX’s compiler (XLA) set to deterministic operations. Two independent runs of the 12 benchmark seeds on eight nodes produced identical mask estimates, visit histories and step counts.

We first reproduced the notebook’s CPU example bitwise over 359 steps. The V100 gave voxel-identical masks on 10 of the 12 benchmark seeds and near-identical masks on two long dendrites, with mask IoU of 0.987 and 0.996 (within 1.3%). The GPU runs therefore agree closely with the CPU reference but are not identical to it.

### Fast tracer

The fast tracer keeps the image and the object’s mask estimate on the GPU, computes the maximum of each of the six faces of the output box on the GPU, and returns six scores and positions per step. FFN’s queue of candidate positions, its record of visited positions and its stopping rule run on the CPU, in a function that repeats the update of FFN’s movement rule (FaceMaxMovementPolicy in the FFN code). That traces were unchanged was tested by comparing the checksums of the mask estimate and of the visit history, and the step count, with the recorded reference runs, or, for mixed precision on the 12 benchmark seeds (no recorded run), with the reference path run in the same job. Per-step times exclude per-trace setup for both paths.

The 624 checks comprised the 300 fresh and 12 benchmark seeds, each in float32 and mixed precision. The speed-up was 1.12× in float32 (17.16 against 19.27 ms per step) and 1.43× in mixed precision. Mixed precision with the fast tracer was 3.2× faster than the float32 reference on the same 12 seeds and nodes, and 3.0× faster on the fresh seeds in separate jobs.

### PyTorch port and batched tracing

The authors’ network was exported to PyTorch 2.7.1 and checked against their JAX network on 15 inputs recorded every 24th step of the notebook trace: the largest difference in the network’s output logits was 4.1 × 10^−5^ on a CPU and 4.5 × 10^−5^ on a B200 (float32, TF32 off), and no voxel crossed the 0.6 threshold; on the B200 the notebook trace was reproduced with the same 359 steps, visit history and masks. The PyTorch tracer keeps the image, the mask estimate and the network on the GPU, computes the six face maxima there, and runs FFN’s move-choosing logic on the CPU, as the fast tracer does; it copies back only the bounding box of the visited boxes. The batched tracer keeps several traces open at once (up to a set number, the batch width: 32 for fast FFN), evaluates their boxes in one network call per round and returns the face maxima of all of them in one transfer; a finished trace is replaced by the next object in the same round. Timing runs traced the 512 crop-11 objects from seeds at the deepest point of each object, on one B200 per job with TF32 off; crop time includes the encoder for the encoder–decoder student and the image transfer for the other models. That batching leaves traces unchanged was tested per object (step count, and checksums of the mask and visit history) for full FFN at batch widths 1 and 8 (mixed precision) and 1 and 32 (float16, scaled stream), and for the encoder–decoder student at widths 1, 8 and 32 (mixed precision, scaled stream).

### Variants, number formats and stream scaling

Step policies (skip enclosed, postpone, postpone and drop) change FFN’s movement queue; block drops remove residual blocks chosen by a screen of 1,054 recorded network inputs, each evaluated once without tracing (open loop). Number formats evaluate the network in float16 or bfloat16, optionally with LayerNorm or the output head kept in float32. On the recorded inputs, bfloat16 changed 0.02% of voxel decisions, against 0.006% for float16, and created a large new merge on a benchmark seed. The block-drop variants were defined before their screen ran, and all three step policies were benchmarked. In the PyTorch port, float16 runs convolutions, activations and residual additions in float16, while LayerNorm statistics are computed in float32 and inputs and outputs are float32; mixed precision runs the final LayerNorm, ReLU and output convolution in float32. Stream scaling, added after the non-finite outputs were seen on crop 11, multiplies the last convolution of the input stem (for the encoder–decoder student, the features and the last convolution of the mask stem) and of every residual block by 1/16. Because LayerNorm removes the scale, in exact arithmetic this changes only the relative size of LayerNorm’s constant (10^−6^). In float16 it also changes rounding, and 1,119 of 581,280 scaled FFN weights become subnormal (too small for float16 to store at full precision). Fast FFN denotes full FFN in mixed precision with the scaled stream and 32 objects at once; the students’ fast setting is the same.

### Student FFNs and distillation

#### 8-block and 4-block students

These keep full FFN’s design with fewer residual blocks. Each consists of the authors’ input layer, the last residual blocks of full FFN, LayerNorm, ReLU and the output convolution. The 8-block student keeps blocks 13–20 undilated (472,993 parameters). The 4-block student keeps blocks 17–20 with dilations 1, 2, 4 and 1 (251,297 parameters). Both take FFN’s own input, the image box and the mask box, with the image read from the normalized crop held on the GPU in float32. All weights were initialized from the authors’ and all were trained.

#### Encoder–decoder student

The encoder is full FFN’s input layer, restricted to its image channel, followed by residual blocks 1–16 (915,424 parameters), kept fixed. It runs once per crop in float32, in tiles with a 34-voxel overlap that give the same result as a single pass, and its features are stored in float16. At each step, the decoder (250,369 parameters) takes the features of the current 33^3^ box, adds the mask through a mask stem of two 3^3^ convolutions (the second initialized to zero), and applies residual blocks 17–20 with dilations 1, 2, 4 and 1, LayerNorm, ReLU and the output convolution, initialized from the authors’ weights. Initialized this way but without dilation, the student equals full FFN wherever the mask is still unknown; dilation removes this equality. We also trained the undilated decoder as a control.

#### Training (round 0)

All three students were trained in the same way. Training samples came from full FFN’s traces of crops 0–11 with the notebook’s settings, seeded at the deepest point of each large labeled object. We kept steps 0–3 of every trace and each later step with probability 1/4, giving 481,646 samples from 5,346 traces (crops 0–10 for training, crop 11 for validation). Each sample is a box, the mask input at that step and full FFN’s output. The loss was binary cross-entropy between the student’s logits and full FFN’s probabilities over the whole box. Training used AdamW (learning rate 3 × 10^−4^, 500 warm-up steps, cosine decay, no weight decay, batch 32, TF32 allowed) for 400,000 steps. We kept the checkpoint with the lowest validation loss on 4,096 crop-11 samples.

#### Training on the students’ own traces (round 1)

Each round-0 student traced crops 0–10 on its own, and full FFN labeled the boxes and masks it reached, sampled in the same way. Training continued from the round-0 checkpoint for 150,000 further steps on the original samples plus these new ones, with the learning-rate schedule restarted. The new samples numbered 323,801 for the encoder–decoder student, 249,851 for the 8-block student and 266,270 for the 4-block student. The round-1 best checkpoint was chosen among round-1 checkpoints only.

#### Choosing checkpoints, and training time

Trace F1 on crop 11 chose between the dilated and undilated decoders and between rounds for the encoder–decoder student, and among the round-0 best, round-1 best and round-1 last checkpoints for each block student. On one B200, rounds 0 and 1 took 4.0 h and 1.7 h for the encoder–decoder student, 6.7 h and 2.6 h for the 8-block student (round 0 ran as two consecutive jobs that continued one learning-rate schedule and batch sequence) and 4.0 h and 1.6 h for the 4-block student.

### Single-pass vision transformer

The network (JAX/Flax) takes a 128^3^ block. A three-level convolutional encoder (16, 32 and 64 channels; strides 1, 2, 2) feeds a transformer over 2^3^ patches of the quarter-resolution features (4,096 tokens of width 384, learned position embedding, 8 pre-norm blocks with 6-head global self-attention and 4× MLPs); a decoder with transposed convolutions and encoder skips returns to full resolution. It predicts six affinity channels, offsets (1,0,0), (0,1,0), (0,0,1), (3,0,0), (0,4,0) and (0,0,4) (z, y, x), and a neuron (foreground) channel. Training used random blocks from crops 0–11 (batch 2), flips, x–y transposition and intensity augmentation, class-balanced binary cross-entropy, AdamW (peak learning rate 3 × 10^−4^, weight decay 0.05, 1,000-step warm-up, cosine decay), float16 compute with static loss scaling, and skipped steps with non-finite gradients.

### SegNeuron

SegNeuron (Zhang et al., 2024) was used at commit ea6f0c9 with its released checkpoint (checksum verified before every job). Zero-shot inference used the authors’ inference script at native resolution. Fine-tuning started from the released model, which was pretrained on 16 EM datasets with more than 22 billion voxels (Zhang et al., 2024), and used the authors’ network (MNet), weighted binary cross-entropy on affinities and boundaries, Adam (*β* = 0.9, 0.999; *ε* = 0.01; weight decay 10^−6^; AMSGrad) and their augmentations except dataset mixing, on random 20 × 128 × 128 patches from crops 0–11, batch 4 (batch 8 did not fit a 16 GB V100), 64,000 iterations, learning rate decaying from 10^−3^ to 10^−5^ (power 1.5), seed 666; validation on 32 fixed patches of crop 12 every 1,000 steps chose the checkpoint (the last).

### Post-processing and scoring

Our post-processing removes predicted background (neuron probability < 0.5), seeds a watershed of the boundary map at local maxima of the anisotropic distance transform of confident neuron voxels (restricted to neuron voxels), agglomerates touching fragments greedily by their mean nearest-neighbor affinity across the shared boundary (Lee et al., 2017; Zlateski and Seung, 2015), and cuts the agglomeration at a threshold chosen on crop 12 (0.6 for fine-tuned SegNeuron, 0.8 zero-shot, 0.5 for the ViT). FRMC, SegNeuron’s own post-processing, is scored as released and with predicted background removed. A seed’s segment is the segment containing its seed voxel; recall, precision and F1 are computed as for FFN.

### Training on newer GPUs

The fine-tuning code ran unchanged on A100 (80 GB PCIe), H100 (80 GB SXM) and B200 GPUs in two computing clusters, with PyTorch 2.7.1 (CUDA 12.6 builds; CUDA 12.8 for the B200, all other packages identical). All training data were checked against their checksums after transfer. Batch-size experiments on the B200 used a copy of the training script that adds three options (base learning rate, linear warm-up, validation interval) and is otherwise unchanged; the base learning rate was 10^−3^ × (batch/4)^½, with a 5% warm-up for batches above 4.

### Timing and cost comparison

On crop 12 both methods ran in one cluster job on one Tesla V100-SXM2-16GB with 8 CPU cores (Supplementary Fig. 6). FFN time is per-seed wall time (image copy, trace and mask) plus a one-time setup (model load, compilation, warm-up trace). SegNeuron time is the wall time of the authors’ inference process plus our single-process CPU post-processing. Both runs reproduced their earlier recorded results exactly before timing was accepted. On the test crops, the B200 crop time of each FFN run is its traces plus the image transfer (and, for the encoder–decoder student, the encoder), measured after the network was loaded and a warm-up had run; SegNeuron’s is measured as on the V100 and so includes process start-up, model loading and reading and writing its affinities. SegNeuron was timed on the B200 in a separate run, planned after the test results were known but specified before it ran: the same checkpoint, threshold, scripts and objects as its V100 run, one B200 and 8 CPU cores per crop, with the inference environment’s PyTorch 2.7.1 in its CUDA

12.8 build. Its pre-specified outcomes were the number of crops on which SegNeuron was cheaper than each B200 method, and the break-even object count (SegNeuron’s crop time divided by the method’s time per object), for each crop and from the ten crops’ totals. Without SegNeuron’s process start-up, the break-evens fell slightly (to 375 objects per crop against fast FFN, from 389), SegNeuron was cheaper than the encoder–decoder student on 3 crops rather than 2, and the other crop counts were unchanged. An analysis script written in advance rejected any result not run on a B200, run on different input files or run with different package versions. The whole-brain estimate in the Discussion divides 1 mm^3^ by the tissue volume of a 500^3^-voxel crop at 18 × 18 × 24 nm (9 × 9 × 12 *μ*m, 972 *μ*m^3^; about 1.03 million crops) and multiplies by each method’s mean crop time over the ten test crops on one B200 (Table 1: 1,298 s for full FFN in float32 one at a time, 269 s for fast FFN, 228 s for SegNeuron and 97 s for the 4-block student). A year is 365.25 days, and a mouse brain is taken as 500 mm^3^ (Wellcome, 2023). LICONN imaged about 10^6^ *μ*m^3^ of tissue (native scale) in 6.5 h, an effective rate of 17 MHz including stage movement and tile overlap (Tavakoli et al., 2025). At that rate, the 972 *μ*m^3^ of one crop takes about 23 s to image, against fast FFN’s mean crop time of 269 s.

For the comparison without process start-up, SegNeuron’s inference was timed by its own loop rather than the whole process. Its CPU post-processing still read the affinities from storage.

SegNeuron’s B200 and V100 runs agreed object by object: mean F1 differed by 0.00003, and 2 of the 4,579 objects differed by more than 0.1. Its per-crop mean F1 agreed within 0.0004. Table 1 therefore gives SegNeuron’s V100 accuracy beside its B200 time.

### Measurement scope and visualization

The study covers one volume at one depth. Timing estimates come from single jobs per setting. Repeated settings in separate B200 jobs gave identical traces and times within 3%. The test’s own jobs ran on four B200 and seven V100 nodes; methods on the same crop used GPUs of the same model on different nodes. Neither implementation was optimized for the B200, and the B200 FFN measurements use our PyTorch port and tracer rather than the authors’ JAX code. SegNeuron’s CPU post-processing took 131–138 s per crop on one node and 197–228 s on the other, against 47–53 s of GPU time. It was cheaper than fast FFN for all five crops on the first node and two of five on the second. With one run per crop, the node and crop effects cannot be separated. A batched tracer’s time per object is an average at its crop’s own object count, so break-evens far from the observed 401–532 large objects are extrapolations. The cost of tracing smaller objects was not measured.

FFN traces were scored individually without the original authors’ consensus, agglomeration and proofreading. They can overlap: of the voxels covered by full FFN’s traces in mixed precision on the V100, 2.8% on crop 12 and 7.3% on the test crops lie in two or more traces, whereas SegNeuron returns a partition. Precision ignores unlabeled voxels for both methods, so unproofread neurites absorbed into a segment do not count as errors. For Fig. 3, three objects were drawn without replacement from the 4,579 test objects, listed crop by crop in the test’s object order, with NumPy’s random number generator (seed 20261111), without reference to any score. A fourth object was drawn afterwards to show a merge: one object, with seed 20261203, from the 1,742 test objects on which at least one method’s test reconstruction contained a merge. Each method was re-run on the drawn objects’ crops on one B200 as in the test: full FFN in float32 one at a time on the drawn objects, the other models on the whole crop 32 at once, and SegNeuron’s post-processing from its B200 run’s saved network outputs. Before rendering, every reconstruction was checked against the test’s records: each trace’s steps and mask and history checksums, and SegNeuron’s recall, precision and F1 for the object, all matched exactly. Full FFN in float32 32 at once is not shown because its traces equal those one at a time on every test object. Surfaces are marching cubes on the voxels followed by Taubin smoothing, in voxel units without anisotropic scaling. The draw’s mean F1 is 0.90 for full FFN in float32 and 0.89 for fast FFN, close to their test means of 0.885, but 0.78, 0.62, 0.64 and 0.73 for the encoder–decoder, 8-block and 4-block students and SegNeuron, against 0.857, 0.859, 0.837 and 0.828, so these three objects are harder than average for the other methods.

### Reproducibility and use of AI tools

Each study has a design and a results document, and most have an evidence file whose automated tests check that the code that ran matches the repository (by checksum), that outputs are the recorded ones and that the reported numbers follow from them. Designs were written before the runs, except for the exploratory newer-GPU training runs, which were recorded afterwards from their logs. The repository’s index lists every study in the order of this paper and marks where a record is missing. The work was carried out with an AI coding agent (Claude Code, Anthropic) under a review workflow: each milestone had a written task contract, an independent method check by a second model and an evidence review by a third, and the human author made all research decisions, including the tolerance change reported above.

## Data availability

LICONN data are publicly available from the original authors (Tavakoli et al., 2025). The networks trained in this study, the run records behind every reported number and the code that produced them are deposited at Zenodo (https://doi.org/10.5281/zenodo.24764494).

## Code availability

Code, designs, results and evidence tests: https://github.com/dushanw/liconn_v2 (MIT license).

## Acknowledgements

DNW acknowledges support from the National Institutes of Health (NIGMS R01GM160726). We thank the LICONN authors for making their images, proofread segmentation and trained networks public, and Reto Fiolka for discussions that led to this work.

