## Supplementary Information for "Accelerating neuron reconstruction toward whole-brain light-microscopy connectomics"

### Supplementary Note 1 | Low-yield steps, step policies and block removal

Many tracing steps add little. We recorded every step of 11 of the 12 benchmark seeds (the longest trace was left out). We called a step low-yield if, within its $33^3$-voxel box, fewer than 359 voxels (1% of the box) were newly predicted or changed their decision at the 0.6 threshold, and the step added no new position to FFN’s queue; steps that changed nothing at all were counted separately. By this definition, set before the analysis, 15% of steps were low-yield. A looser version that counted only newly predicted voxels inside the neuron gave 34%. A logistic regression on eight features of the mask estimate before each step, such as the fraction of the box not yet predicted, identified low-yield steps with AUC 0.91 (trained on ten seeds and tested on the eleventh, in turn). Part of this score, however, comes from the definition itself: a step whose box still has 359 or more unpredicted voxels cannot be low-yield, and that count is known before the step runs.

We then tested three ways to avoid such steps (Supplementary Fig. 2), each based on U, the number of unpredicted voxels in a candidate box. Skip enclosed does not evaluate a box with $U = 0$. Postpone moves a box with $U < 359$ to a second queue that is used only when the main queue is empty. Postpone and drop does the same, but skips a postponed box if U has fallen to 0 by the time it comes up. A variant passed only if, against full FFN in float32 on the 12 benchmark seeds, mean recall and mean precision each fell by at most 1 percentage point, the share of the mask on unlabeled voxels rose by at most 1 point, no seed’s recall fell by more than 1 point, total merged voxels grew by at most 1% and no seed gained a new merge (the 1% rule). All three policies were benchmarked. They saved 8.6–34.1% of steps, but single seeds lost 1.2–2.4 recall points, so all failed.

To choose blocks to remove, we ran the network with each residual block left out on 1,054 recorded inputs (every 8th step of the 12 benchmark traces) and measured the share of output voxels whose decision changed. Before this screen, we defined up to four variants: the single block with the fewest changes, and the largest sets, built by adding one block at a time, that kept the changes below 0.1%, 0.5% and 2%. No block stayed below 0.5%, so two variants were benchmarked: the best single block (1.2% of decisions changed) and the best pair (1.7%). Traces then stopped earlier: mean recall fell by 3.4 and 10.5 points, and single seeds lost up to 40 points. Both failed the 1% rule.

Float16 caused 10 early stops on 300 seeds. We compared each of these traces step by step with its float32 trace, together with 10 control seeds from the same crops and classes that had no new errors. Float16 traces diverged from float32 in all 20, controls included, mostly by moving to a different voxel on the same face of the box. Divergence alone therefore does not explain the early stops. We did not determine whether diverging traces later rejoined, or why some ended early while others recovered.

### Supplementary Note 2 | A single-pass vision transformer trained from scratch

We also trained a single-pass 3D vision transformer (***Dosovitskiy et al., 2021***; ***Hatamizadeh et al., 2022***) from scratch on the 12 training crops. It reads a $128^3$ block through a convolutional encoder, applies global self-attention over 4,096 tokens of $8^3$ voxels, and predicts short- and long-range affinities with a convolutional decoder (Methods). Training stopped automatically at step 67,344 of 170,000, when nearly every gradient became non-finite. The last checkpoint before this failure reached a mean F1 of 0.531 on the dense-model tuning crop (recall 0.502, precision 0.826; Supplementary Fig. 4a). On average, only half of each neuron ended up in the seed’s segment; 40% fell in other segments and 9% was called background (Supplementary Fig. 4b).

The post-processing itself could segment this crop well: given affinities and foreground derived from the labels, it reached F1 0.924. Replacing only the foreground or only the affinities with label-derived versions reached 0.744 and 0.778, so neither alone came close. These substitutions do not, however, show how much of the gap each output causes. We treat this run as an unfinished pilot rather than evidence against single-pass segmentation. It led us to start from a pretrained model instead.

### Supplementary Note 3 | Fine-tuning SegNeuron on newer GPUs

Fine-tuning SegNeuron on one 2017-generation V100 took 19.2 h for 64,000 steps at batch 4. Validation loss on 32 fixed tuning patches fell from 2.05 for the released model to 0.52 within 1,000 steps, and was still falling slowly at 0.398 when training ended (Supplementary Fig. 5c).

Newer GPUs ran the same code much faster (***NVIDIA Corporation, 2020***, ***2022***, ***2024***) (Supplementary Fig. 5a). At batch 4, a step took 1.08 s on the V100, 0.68 s on an A100 (PCIe), 0.21 s on an H100 (SXM) and 0.14 s on a B200, 7.7× faster than the V100. The V100, A100 and H100 times are from steps 101–200 of 200-step test runs, and the B200 time is the steady state over 6,400 steps. The GPU type did not visibly change training: after 200 steps, validation loss ranged only from 0.7015 to 0.7018 across the four types, despite numerical differences such as TF32 convolutions on newer GPUs (***NVIDIA Corporation, 2020***). Data loading was not the bottleneck: raising the number of loading workers from 6 to 16 did not change speed on the A100 or H100.

Larger batches made each patch cheaper but training less effective. On the B200, larger batches used more of its 180 GB of memory, and going from batch 4 to batch 32 cut the time per training patch from 35.2 ms to 25.0 ms (1.4×; Supplementary Fig. 5b). For the same 25,600 patches, however, validation loss rose steadily with batch size: 0.460, 0.475, 0.491 and 0.513 for batches 4, 8, 16 and 32 (Supplementary Fig. 5c). These runs scaled the learning rate with the square root of the batch size (***Krizhevsky, 2014***; ***Malladi et al., 2022***) and used a 5% warm-up above batch 4 (***Goyal et al., 2017***). A full-length run at batch 48, on the same 256,000 patches as the V100 run, finished in 1.8 h but ended at a validation loss of 0.425 against 0.398, and with more different-neuron pairs above 0.5 (0.754 against 0.717). Segmentation accuracy was not measured for these runs. Judged by validation loss, the higher throughput did not make up for the fewer weight updates, as expected when the learning-rate schedule is not re-tuned for each batch size (***Shallue et al., 2019***). A full batch-4 run on a B200 would take about 2.5 h.

### Supplementary Note 4 | Student FFN speed and the crop-12 check

On the student tuning crop (crop 11) at the fast setting (32 objects at once, one B200), the encoder–decoder student took 151 s, of which 46 s (30%) went to its encoder, still computed in float32. The 8-block student’s step costs more than the encoder–decoder student’s decoder step (0.77 against 0.56 ms), but it needs no encoder and took fewer steps (168,628 against 186,072). The 4-block student’s step costs the same as the decoder step, and it also needs no encoder, but it is less accurate. The two designs differ in several ways at once (image context, depth of image processing, fixed or trained weights, feature precision and how the mask enters), so we cannot say which of these explains the difference between them.

Traced one object at a time in float32, the ranking changes: the encoder–decoder student took 411 s, the 8-block student 564 s and the 4-block student 362 s. Without batching, step cost dominates, and the encoder–decoder student’s steps are cheap. The 8-block and encoder–decoder students have similar mean F1 (0.870 and 0.876), but they trace individual objects differently: 50 objects fall and 38 rise by more than 0.1 F1 from one to the other.

Unlike full FFN, the block students lost a little accuracy at the fast setting compared with their own float32 runs. Mean F1 fell by 0.004 for the 8-block student (11 objects fell by more than 0.1 and 6 rose) and by 0.003 for the 4-block student (7 fell and 6 rose). The encoder–decoder student needed the stream scaling: without it, its outputs became non-finite in float16, and its mean F1 on the first 10 objects of the crop fell to 0.02–0.03, against 0.96 in float32. Plain float16, including the output head, made it 3% faster but lowered its F1 to 0.873.

Before the test, the encoder–decoder student also had to pass a check on crop 12 (Methods, Study design and evaluation). With both networks in float32, one object at a time on one B200, it reached mean F1 0.866 on the 457 objects against 0.888 for full FFN, and took 479 s against 1,074 s (2.24× faster; Supplementary Fig. 3). Each step was 3.5× cheaper, but it took 39% more steps and spent 54 s on its encoder. It passed both criteria, a mean F1 of at least 0.86 and at most half of full FFN’s time, narrowly. Runaway traces were its main weakness: 16 traces that took at least three times full FFN’s steps held 637 of its 751 merges (full FFN: 102 merges), and their F1 deficit alone (0.288 against 0.596) was larger than the margin by which it passed the F1 criterion. On the other 441 objects, its mean F1 was 0.887 against 0.899. The block students were developed after this check and were not scored on crop 12; all three students were compared with full FFN on the test crops.

### Supplementary Note 5 | Time on the tuning crop

On the dense-model tuning crop (crop 12), fine-tuned SegNeuron was 2.2× faster than full FFN for the 457 scored objects, with both run in one job on one V100 with 8 CPU cores (Supplementary Fig. 6). FFN ran in mixed precision with the fast tracer. SegNeuron took 534 s for the whole crop: 214 s of network time, 37 s of process setup, input and output, and 283 s of single-process CPU post-processing, 272 s of it watershed. FFN took 1,154 s, of which 911 s was tracing over 137,723 steps and the rest was per-trace image copies and mask extraction, plus a one-time 79 s setup.

At FFN’s mean time per object, FFN was cheaper below about 212 objects per crop (180 including its setup), and SegNeuron above. The crop holds 1,541 labeled objects. SegNeuron’s single pass segments all of them, including the 1,084 that FFN did not trace, but we scored only the 457. The test crops repeat this comparison on ten unseen crops and two GPUs (main text, Table 1 and Fig. 4; Supplementary Table 2).

### Supplementary Note 6 | Numerical precision and student FFNs on the tuning crops

Keeping the output head in float32 reduced the share of steps whose queued moves differed from float32 from 84% to 16%. In the held-out float16 comparison, two dendrites each absorbed about 0.68 M voxels of a neighboring neuron; their float32 traces contained none and 2,571 of those voxels. Float16 made network evaluation 3.7× faster on the V100, and batching eight mixed-precision traces on the B200 made tracing 2.4× faster than one at a time. These two speed-ups come from different changes (Methods).

On the B200 tuning crop, full FFN in mixed precision produced 4,472 non-finite output values over its 512 traces, including warm-up. Dividing the residual stream by 16 removed them. The scaling itself changes traces: in plain float16, traced one object at a time with scaling as the only difference, every trace differed somewhere from its unscaled counterpart. With scaling, fast FFN took 230 s, or 1.44 ms per step, 5.1× faster than full FFN in float32 one object at a time. Its mean F1 was 0.902 against 0.898; four objects lost more than 0.1 F1 and eight gained as much. Computing the output head in float16 as well saved 1.6% per step, but traces needed 6.8% more steps, so it was 5% slower overall; mean F1 fell to 0.893, and merges rose from 106 to 133.

On the test crops, fast FFN was 4.8× faster than full FFN in float32 one object at a time. Tracing 32 objects at once made float32 1.49× faster without changing any trace, and fast FFN’s number format, also with 32 objects at once, gave a further 3.25×. Full FFN in mixed precision on the V100 also reached a mean F1 of 0.885 on the test crops, yet differed from fast FFN by more than 0.1 F1 on 182 objects. The two differ in framework, GPU and stream scaling, so they are not repeat runs of the same method.

Between the two training rounds, the encoder–decoder student’s validation loss on full FFN’s samples barely changed (0.2631 to 0.2628), while its mean F1 on crop 11 rose from 0.831 to 0.876 (Supplementary Fig. 1d). After the first round, its recall was 0.753, against 0.868 for full FFN. The undilated control decoder was not continued into the second round (Supplementary Fig. 1d). After the second round, float32 traces on crop 11 contained 339 merges for the encoder–decoder student, 260 for the 8-block student and 337 for the 4-block student, two to three times full FFN’s 112. Here a merge is a piece of another labeled object of at least 1,000 voxels, summed over traces. The students had 11, 11 and 15 runaway traces. Supplementary Table 1 gives their times and accuracy at the fast setting.

**Supplementary Table 1. Student FFNs on the student tuning crop.** The 512 objects of crop 11 on one B200, all at fast FFN’s setting (mixed precision, scaled residual stream, 32 objects at once), as in Supplementary Fig. 1c. Crop 11 was used to choose settings and which saved version of each student to use, so these are not test results. A separate run of fast FFN took 230 s.

| method | mean F1 | crop time |
| --- | ---: | ---: |
| fast FFN | 0.902 | 229 s |
| encoder–decoder student | 0.876 | 151 s |
| 8-block student | 0.870 | 130 s |
| 4-block student | 0.841 | 98 s |

On the test crops, the encoder–decoder, 8-block and 4-block students were 1.5×, 1.7× and 2.8× faster than fast FFN, or 7.3×, 8.4× and 13.4× faster than full FFN in float32. Their mean per-crop F1 deficits were 0.028, 0.026 and 0.049; the exact estimates, intervals and outcomes are in Methods.

### Supplementary Note 7 | Dense-model accuracy and object-level comparisons

Zero-shot, SegNeuron reached mean F1 0.500 on the dense-model tuning crop with our post-processing and 0.553 with its own. It found neurons well but separated them poorly: it distinguished neuron from background with AUC 0.917, but same-neuron from different-neuron voxel pairs with AUC of only 0.67–0.69, and 86–87% of voxel pairs straddling two neurons received an affinity of at least 0.5.

Fine-tuning fixed much of this. Recall rose to 0.801 and precision to 0.926, for mean F1 0.823 (0.785 with SegNeuron’s own post-processing), and the same- against different-neuron AUC rose to 0.85. The share of an object’s voxels lost to other segments fell from 37% to 15%; 419 of the 457 objects improved, and the number with F1 $\geq$ 0.9 rose from 36 to 249.

Full FFN (mixed precision, V100) was still more accurate on this crop: mean F1 0.891, recall 0.859 and precision 0.970, with higher F1 than SegNeuron on 340 of the 457 objects. The median per-object difference in FFN’s favor was 0.015, and the 90th percentile was 0.31. SegNeuron’s segments contained 249 pieces of other labeled objects of at least 1,000 voxels, 15.3 M voxels in total, against FFN’s 93 pieces and 4.0 M voxels. Among ten randomly drawn tuning-crop neurons that we inspected whole, SegNeuron’s worst case merged with 27 neighbors at a dendritic branch point, where full FFN merged with two.

On the test crops, FFN’s mean per-crop advantage was 0.058 F1, close to the 0.07 gap on the tuning crop. Fast FFN had higher F1 than SegNeuron on 3,429 of the 4,579 test objects, and full FFN in mixed precision on the V100 on 3,426. SegNeuron placed 29 seeds in predicted background; without those objects, mean F1 was 0.886 for both FFN runs and 0.833 for SegNeuron. SegNeuron had fewer merged voxels than fast FFN (107.7 M against 156.9 M) but more objects with a merge (816 against 627). So, unlike on the tuning crop, where merges stood out, missed and split neurites accounted for much of SegNeuron’s deficit on the test crops.

Supplementary Table 2 gives the test’s two planned V100 runs. Full FFN in mixed precision with the fast tracer, one object at a time, matched the mean accuracy of full FFN’s B200 runs. SegNeuron took 2.3× as long on the V100 as on the B200.

**Supplementary Table 2. The test’s V100 runs.** Each of the ten unseen crops (41–50), containing 4,579 objects in total, ran on one V100 GPU. The columns are defined as in Table 1.

| method | F1 | recall | precision | objects with a merge | merged voxels | time, ten crops | s per object |
| --- | ---: | ---: | ---: | ---: | ---: | ---: | ---: |
| full FFN, mixed precision, fast tracer, 1 at a time | 0.885 | 0.869 | 0.952 | 628 | 146.8 M | 13,531 s | 2.96 |
| fine-tuned SegNeuron | 0.828 | 0.795 | 0.935 | 816 | 107.7 M | 5,351 s | 1.17 |

### Supplementary Note 8 | Break-even object counts on the test crops

The break-even is the number of objects per crop above which SegNeuron is cheaper than a tracer: SegNeuron’s crop time divided by the tracer’s time per object, from the ten crops’ totals (Methods, Timing and cost comparison). On the B200, SegNeuron was cheaper than full FFN in float32 on all ten crops; the break-even was about 80 objects per crop when tracing one object at a time, and 120 with 32 at once. Against fast FFN, the break-even was 389 objects per crop (222–541 across crops). The crops held 401–532 large objects, and SegNeuron was cheaper on seven of the ten. Against the encoder–decoder, 8-block and 4-block students, the break-evens were 587, 674 and 1,075 objects. SegNeuron was cheaper than each of the first two on two crops, and than the 4-block student on none. On the V100, where full FFN traced one object at a time in mixed precision, SegNeuron was cheaper above 181 objects per crop (Supplementary Table 2).

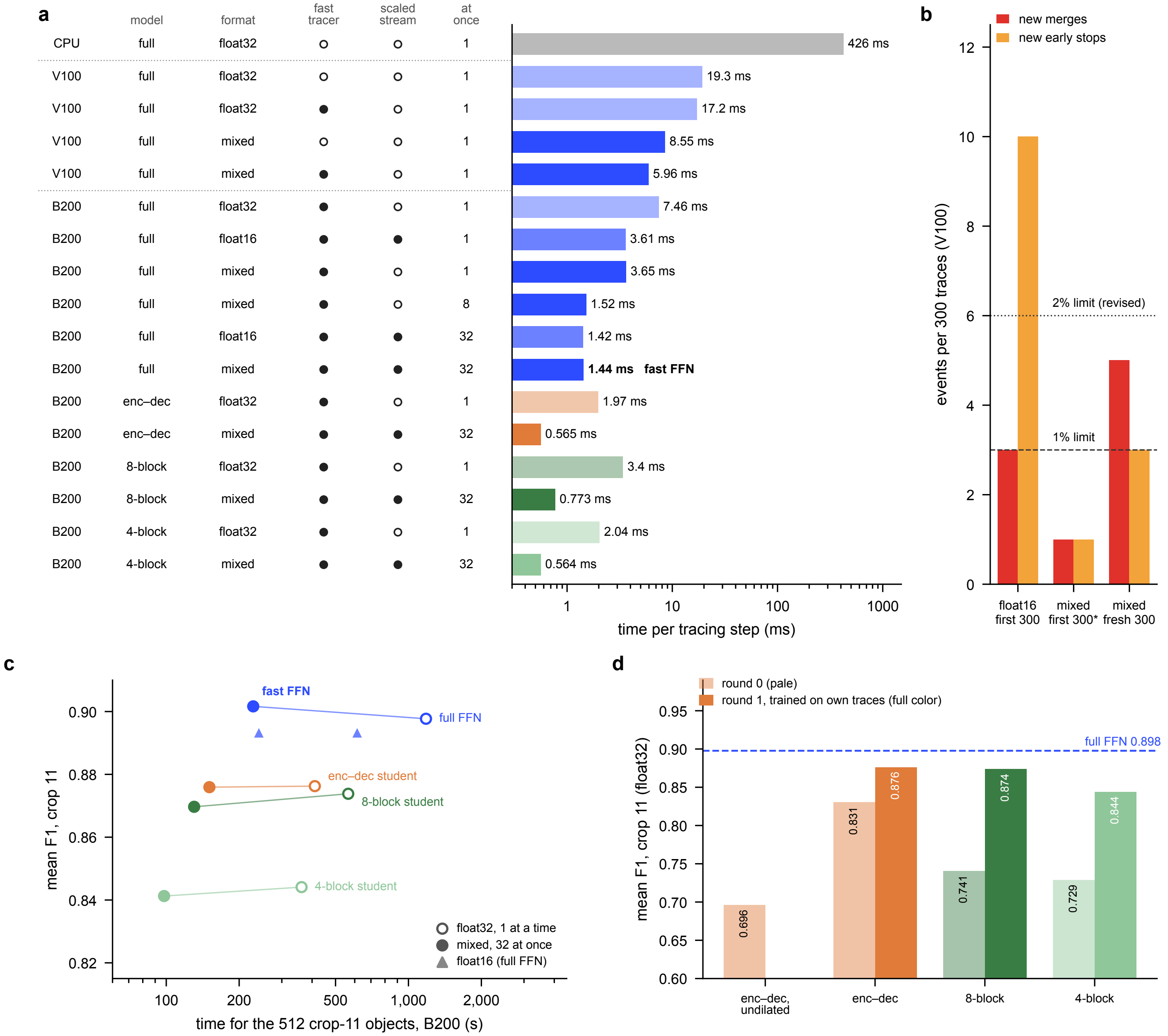


**Supplementary Figure 1. Development of fast FFN and of the three student FFNs.** These runs were used to choose settings and which saved version of each student to use; they are not test results. **a**, Time per tracing step for each condition. The grid on the left gives the hardware, the model, the number format, whether the fast tracer and the 1/16 residual-stream scaling were used (filled dot: yes), and the number of objects traced at once. With several objects at once, the time is the run’s tracing time divided by the steps of all its traces. CPU and V100 rows were timed on the 12 benchmark seeds, and B200 rows on the 512 objects of the student tuning crop (crop 11) with the PyTorch port, which always uses the fast tracer. The encoder–decoder student’s time per step leaves out its encoder, which runs once per crop (included in c). **b**, New merges and new early stops compared with full FFN in float32, on two sets of 300 seeds (V100). *The first 300 seeds were used in choosing mixed precision. Dashed line: the original limit (1%). Dotted line: the revised limit (2%), set after the fresh-seed result. **c**, Mean F1 against the time to trace the 512 crop-11 objects on the B200, for each model in float32 one object at a time (open symbols) and at fast FFN’s setting (mixed precision, 32 at once; filled symbols), and for full FFN in float16 (triangles). **d**, Students’ mean F1 on crop 11 after the first training round on full FFN’s traces (round 0) and after a second round that added training on their own traces (round 1). The undilated control decoder was not trained in round 1.

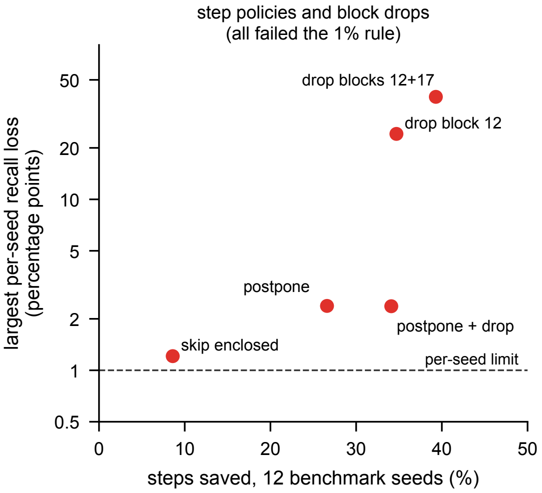


**Supplementary Figure 2. Skipping steps and removing blocks.** Steps saved on the 12 benchmark seeds against the largest recall loss of any seed, for the three step policies and the two block removals (Supplementary Note 1). Dashed line: the largest recall loss allowed for any seed (1 point). All variants failed the 1% rule.

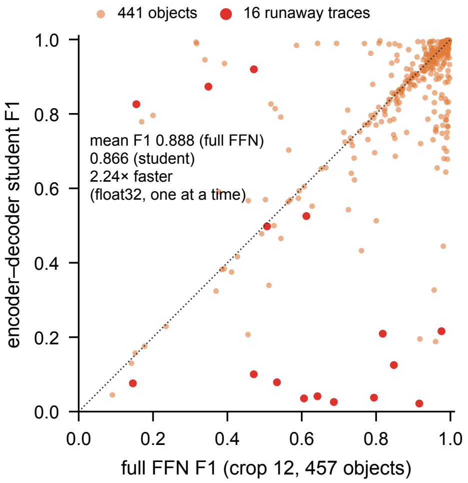


**Supplementary Figure 3. The encoder–decoder student against full FFN on crop 12.** Per-object F1 for the 457 crop-12 objects, with both networks in float32 on one B200. Red: the 16 runaway traces, which took at least three times as many steps as full FFN.

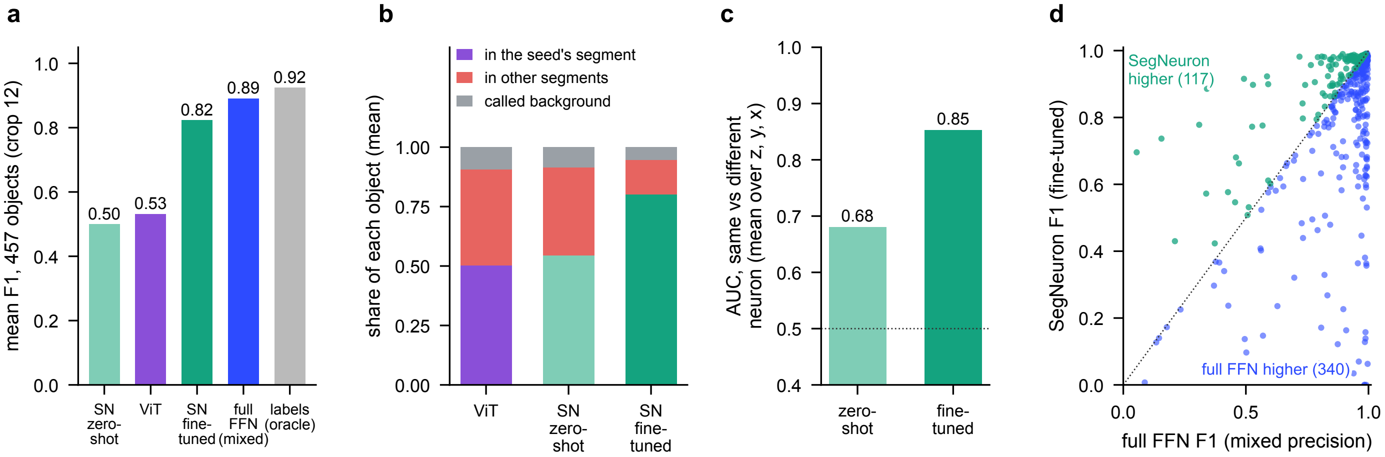


**Supplementary Figure 4. Dense segmentation and FFN on the dense-model tuning crop (crop 12).** **a**, Mean F1 over the 457 objects for SegNeuron (SN) without fine-tuning (zero-shot), the ViT trained from scratch on crops 0–11 (Supplementary Note 2), fine-tuned SegNeuron, full FFN (mixed precision, fast tracer), and the post-processing given outputs derived from the labels (oracle). **b**, Where each object’s voxels end up: in the seed’s segment, in other segments or in predicted background. **c**, How well each model separates voxel pairs from the same neuron from pairs from different neurons (AUC). **d**, Per-object F1 of full FFN against fine-tuned SegNeuron. Crop 12 was used to choose thresholds and which saved version of each trained network to use, so these are not test results.

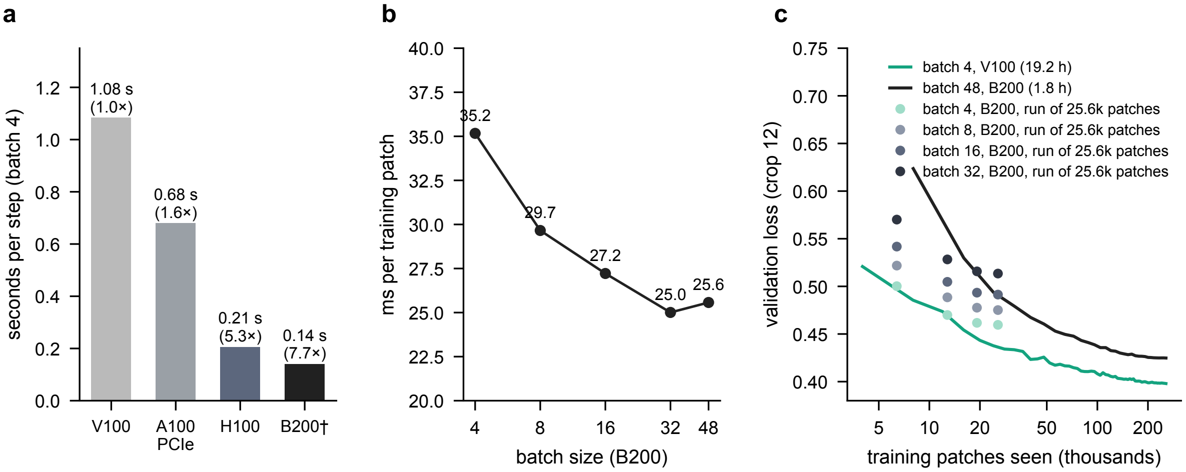


**Supplementary Figure 5. Fine-tuning SegNeuron on newer GPUs.** **a**, Seconds per training step at batch 4: steps 101–200 of a 200-step test run for the V100, A100 and H100, and (†) the median over a 6,400-step run for the B200. **b**, Time per training patch against batch size, on one B200. **c**, Validation loss against the number of training patches seen: the V100 run (batch 4, 64,000 steps), B200 runs with batches 4–32 on the same 25,600 patches, and a full-length B200 run at batch 48. Each run decays its learning rate to $10^{-5}$ over its own length.

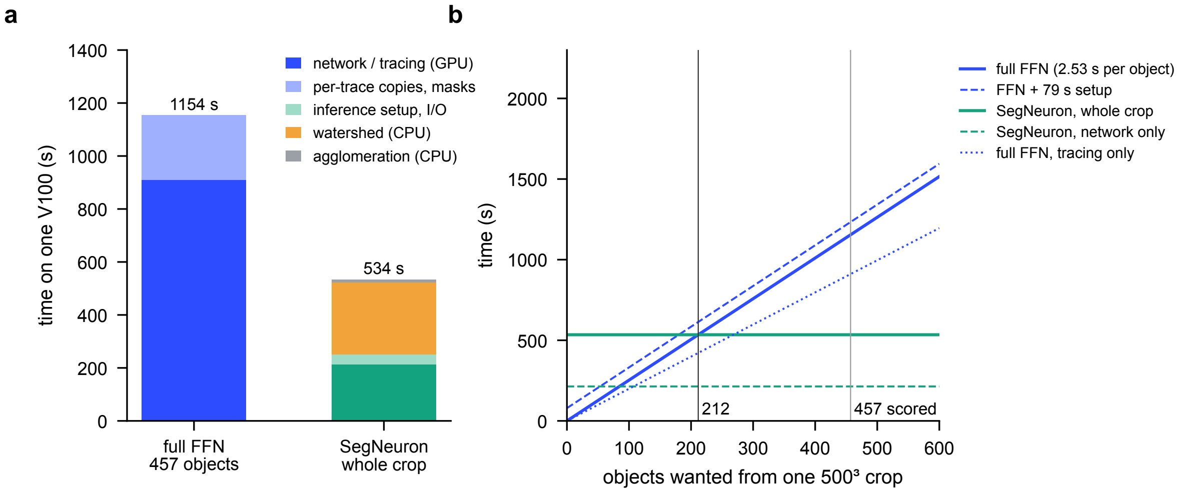



**Supplementary Figure 6. Reconstruction time on the dense-model tuning crop.** **a**, Time for the 457 crop-12 objects on one V100 with 8 CPU cores, broken into parts, for full FFN (mixed precision, fast tracer) and fine-tuned SegNeuron. **b**, Time against the number of objects wanted from one crop. SegNeuron’s cost is per crop and covers all 1,541 labeled objects in it. The vertical line at 212 objects marks the break-even at FFN’s mean time per object. Crop 12 was used to choose SegNeuron’s threshold and which saved version of the fine-tuned network to use.
